# ChAdOx1- and VSV-Bundibugyo virus (BDBV) vaccines, but not VSV-EBOV, uniformly protect ferrets from lethal mucosal BDBV challenge

**DOI:** 10.64898/2026.11.28.769879

**Authors:** Elizabeth R. Wrobel, Alexander T. Sampson, Joseph F. Rhoderick, Rebecca A. Makinson, Finnley B. Gibbons, Sarah van Tol, Jil A. Haase, Kathleen Cordova, Phoebe Tee, Manuel Gannon, Jennifer Cane, Fionn Nok Lam Ma, Pal Parikh, Ninisha Barman, Allan Mujati, Cheen Li, Khiyam Hussain, Sagida Bibi, Guido C. Paesen, Luke Blackwell, Andrea Magri, Matteo Barbaglia, Emma Bolam, Thomas A. Bowden, Claire Powers, Catherine M. Green, Teresa Lambe, Andrea Marzi

**Author notes:** Corresponding authors: Andrea Marzi,; Teresa Lambe. Authors contributed equally (Elizabeth R. Wrobel, Alexander T. Sampson).

## Abstract

Bundibugyo virus (BDBV) is a highly pathogenic filovirus without approved medical countermeasures and is currently causing the second largest filovirus outbreak in the Democratic Republic of Congo (DRC) with over 11,000 confirmed cases and a case fatality rate of ∼48%. Here, we demonstrated the immunogenicity of ChAdOx1-BDBV, a novel ChAdOx1-vectored vaccine expressing the BDBV glycoprotein (GP) that has entered Phase I clinical trials in the UK and Uganda, in mice. Protective efficacy after a single dose of ChAdOx1-BDBV and VSV-BDBV, a vesicular stomatitis virus (VSV)-based vaccine with preclinical efficacy in NHPs, was investigated in a uniformly lethal mucosal BDBV ferret challenge model. We also assessed if VSV-EBOV (trademarked as ERVEBO®), which is FDA-approved for use against Ebola virus, could cross-protect against BDBV infection. All ferrets vaccinated with the ChAdOx1-BDBV and VSV-BDBV vaccines survived the challenge, showed no clinical signs of disease, and had minimal detection of BDBV RNA in the blood. In contrast, all VSV-EBOV vaccinated ferrets had detectable blood viremia and developed disease with only 25% of these ferrets surviving. Both BDBV-specific vaccines induced greater BDBV GP-specific humoral responses than VSV-EBOV. The results of this study directly support the future clinical development of BDBV-specific vaccines for use against the current outbreak in the DRC and future BDBV outbreaks.

## Introduction

In May 2026, an outbreak of Bundibugyo virus disease (BVD) was detected in the Democratic Republic of the Congo (DRC) and declared a public health emergency of international concern (PHEIC) by the World Health Organization (WHO) [1]. Cases have also been reported in France [2], Uganda [3], and more recently, Kenya [4], and Nigeria [5]. There have only been two previous outbreaks caused by Bundibugyo virus (BDBV), which was first identified in an outbreak in 2007 in Uganda and caused a second outbreak in the DRC in 2012 [6, 7]. In contrast to these previous incidences, the 2026 BDBV outbreak has spread rapidly to 8 provinces within the DRC and is associated with 11,536 cases and 5,635 deaths as of November 16^th^, 2026 – making it the second largest orthoebolavirus outbreak recorded to date [8, 9]. Recent reports indicate that the number of reported case counts continues to rise, with the virus spreading into additional geographic regions beyond the initial zones of infection in the DRC [2]. There are no approved BDBV-specific medical countermeasures (MCMs) available.

There were two licensed vaccines against Ebola virus (EBOV), ERVEBO® and Zabdeno/Mvabea. The latter has been withdrawn from the market, however, ERVEBO® a recombinant vesicular stomatitis virus (VSV)-based vaccine expressing the EBOV glycoprotein (GP) (VSV-EBOV) is still available. While VSV-EBOV has been shown to be highly efficacious in nonhuman primates (NHPs) [10, 11] and humans [12] against EBOV, the extent to which it can provide cross-protection against BDBV is unclear, with mixed evidence from preclinical studies [13–16]. The efficacy of VSV-EBOV against BDBV will be assessed in the current outbreak in multiple observational studies [17] and in the Tumaini Phase II/III clinical trial [18].

Several vaccine manufacturers are generating candidate vaccines that encode BDBV GP and are designed specifically to target BVD. ChAdOx1-BDBV is one such candidate vaccine using the same vaccine technology as the Oxford-AZ ChAdOx1 nCoV-19 vaccine, which was licensed in 2020 against COVID-19 and saved an estimated six million lives in 2021 alone [19, 20]. The ChAdOx1-BDBV vaccine has entered Phase I and Phase Ib clinical trials in the UK and Uganda respectively and has been approved for entry into the Tumaini Phase II/III trial in the DRC [21], with over 600,000 doses already manufactured by the Serum Institute of India (SIIPL) for future deployment. Additionally, a VSV-based vaccine encoding the BDBV GP (VSV-BDBV) has also been developed and assessed in multiple preclinical studies. VSV-BDBV has demonstrated a single dose efficacy in a partially lethal NHP challenge model when administered 1 month [15], one week or 3 days [22] prior to challenge. This vaccine is also efficacious as a postexposure prophylactic intervention in NHPs, where 83% of NHPs administered VSV-BDBV at 20-23 minutes after BDBV infection survived [23].

In this study, we assessed the immunogenicity of a single dose of ChAdOx1-BDBV in mice and demonstrate both early and robust immunogenicity after a single immunization. We also assessed the ability of ChAdOx1-BDBV, VSV-BDBV, and VSV-EBOV to protect against mucosal BDBV infection in a uniformly lethal ferret model.

## Results

### ChAdOx1-BDBV induces robust BDBV GP-specific humoral and cellular responses in multiple murine strains

ChAdOx1-BDBV was generated by inserting the BDBV GP gene (2007 Uganda isolate) with a tPA signal peptide into the ChAdOx1 adenoviral E1 locus **(Supplemental Figure 1A)**. Antigen expression was confirmed by Western blot analysis, flow cytometry and immunofluorescence **(Supplemental Figure 1B‒D)**. First, we assessed the immunogenicity of a single dose of ChAdOx1-BDBV in 3 strains of mice to demonstrate its ability to induce robust immune responses in both outbred and inbred (Th1 or Th2 prone strains) mouse strains. Female BALB/c (n=6, n=3 controls), C57/BL6 (n=8, n=3 controls) and outbred CD1 mice (n=10, n=10 controls) were immunized by intramuscular (IM) injection with ChAdOx1-BDBV or a ChAdOx1-GFP control vaccine encoding an irrelevant green fluorescent protein (GFP) transgene **(Figure 1A)**. A single dose of ChAdOx1-BDBV rapidly elicited BDBV GP-specific IgG responses in all three mouse strains. IgM responses were rapidly detected in all C57/BL6 and CD1 mice bled at 7 days post-vaccination (DPV) **(Figure 1B)**, while robust total IgG responses were seen by 7 to 14 DPV before peaking at 14 to 28 DPV depending on mouse strain **(Figure 1C)**. No antigen-specific IgM or IgG responses were observed in control mice immunized with ChAdOx1-GFP. Cellular immunogenicity was assessed by IFNγ-ELISpot in BALB/c and C57/BL6 mice, revealing robust splenic T cell responses to peptides spanning the BDBV GP **(Figure 1D)**. In CD1 mice, T cell responses were profiled by intracellular cytokine staining which demonstrated elevated CD4+ and CD8+ T cell IFNγ, TNFα and IL-2 responses after BDBV GP-specific peptide pool stimulation in ChAdOx1-BDBV immunized mice compared to the ChAdOx1-GFP group **(Figure 1E)**. Overall, we showed that the ChAdOx1-BDBV vaccine is highly and rapidly immunogenic in mice after a single dose. We therefore progressed to evaluation of protective efficacy against BDBV challenge.

**Figure 1.**
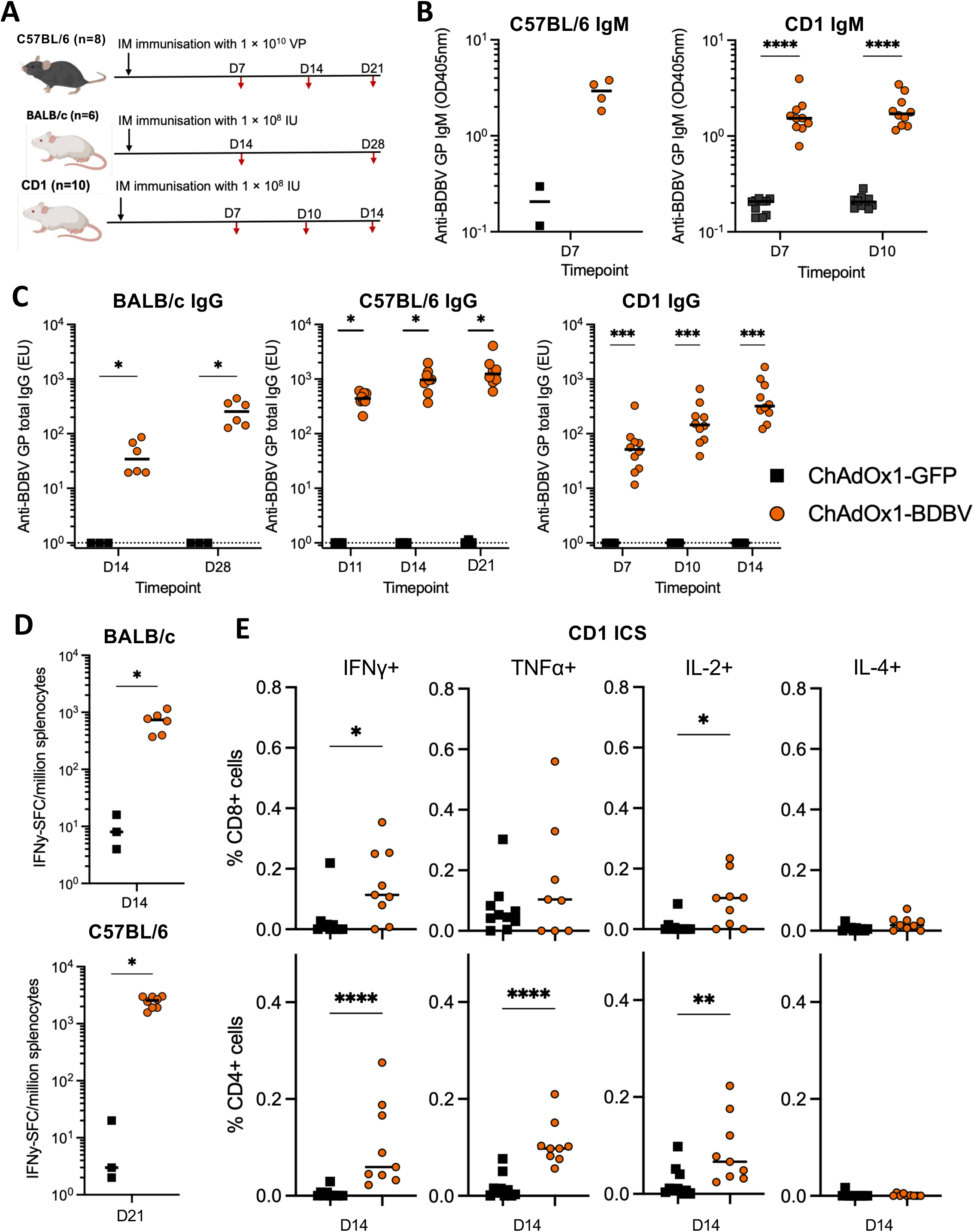
Single-dose immunogenicity of ChAdOx1-BDBV in mice. **A** Schematic illustrating study design for assessment of immunogenicity in C57/BL6 (*top*), BALB/c (*middle*) and outbred CD1 *(bottom*) mice. Group size, immunization dose and bleed schedules are indicated. **B** Anti-BDBV GP IgM titers measured by ELISA at day 7 for a subset of C57/BL6 mice (*left*) and at the day 7 and day 10 timepoints in CD1 mice (*right*). Datapoints represent individual OD405nm readings for each animal, with group medians represented by a horizontal bar. **C** Anti-BDBV GP total IgG titers measured by standardized ELISA in BALB/c mice (*left*), C57/BL6 mice *(middle*) and in CD1 mice (*right*). Datapoints represent the total IgG titer in arbitrary ELISA units (EU) measured for each animal at each timepoint. Horizontal bars show group median values. **D** T cell responses were measured by IFNγ-ELISpot in BALB/c *(top)* and C57/BL6 *(bottom)* mice after splenocyte re-stimulation with three peptide pools spanning the BDBV GP. Individual datapoints represent the summed IFNγ-spot-forming cells (SFCs) per million splenocytes across all three pools for each individual animal, with group medians represented by a horizontal bar. **E** T cell responses were measured by intracellular cytokine staining (ICS) in CD1 mice after splenocyte re-stimulation with a peptide pool spanning the BDBV GP. Plots show the percentage of cytokine secreting CD8+ T cells (*top)* and CD4+ T cells *(bottom)* for IFNγ, TNFα, IL-2 and IL-4 after subtraction of background percentages from unstimulated splenocytes. Individual datapoints represent readings from individual mice, with group medians represented by a horizontal bar. **B to E** Statistical significance was assessed between groups receiving ChAdOx-BDBV and ChAdOx-GFP by Mann-Whitney unpaired t-test with Holm-Šídák test for multiple comparisons. Statistical significance in comparison to the control group is indicated as *p* < 0.05 (*), *p* < 0.01 (**), *p* < 0.001 (***) and *p* < 0.0001 (****).

### VSV-BDBV and ChAdOx1-BDBV, but not VSV-EBOV, uniformly protect ferrets from lethal BDBV mucosal challenge

Groups of 4 ferrets each were vaccinated IM with a single dose of either 1×10^9^ infectious units (IU) ChAdOx1-BDBV, 1×10^6^ plaque-forming units (PFU) VSV-BDBV, or 1×10^6^ PFU VSV-EBOV. A control group (n=4) was left unvaccinated. Intranasal (IN) challenge with a lethal dose of 1,000 TCID_50_ of BDBV occurred 28 DPV (0 days post-challenge, DPC). IN challenge was chosen because natural BDBV infection is likely occurring by exposure to BDBV containing bodily fluids at mucosal sites [24]. We found that 100% of the ferrets vaccinated with either ChAdOx1-BDBV or VSV-BDBV survived the mucosal BDBV challenge **(Figure 2A)**, with none in the VSV-BDBV showing signs of clinical disease and the ChAdOx-1-BDBV group showing mild signs **(Figure 2B)**. In contrast, only 1/4 ferrets vaccinated with VSV-EBOV survived and all displayed severe signs of disease, viremia and shed the virus. As expected, all control ferrets succumbed to infection by 8 DPC.

**Figure 2.**
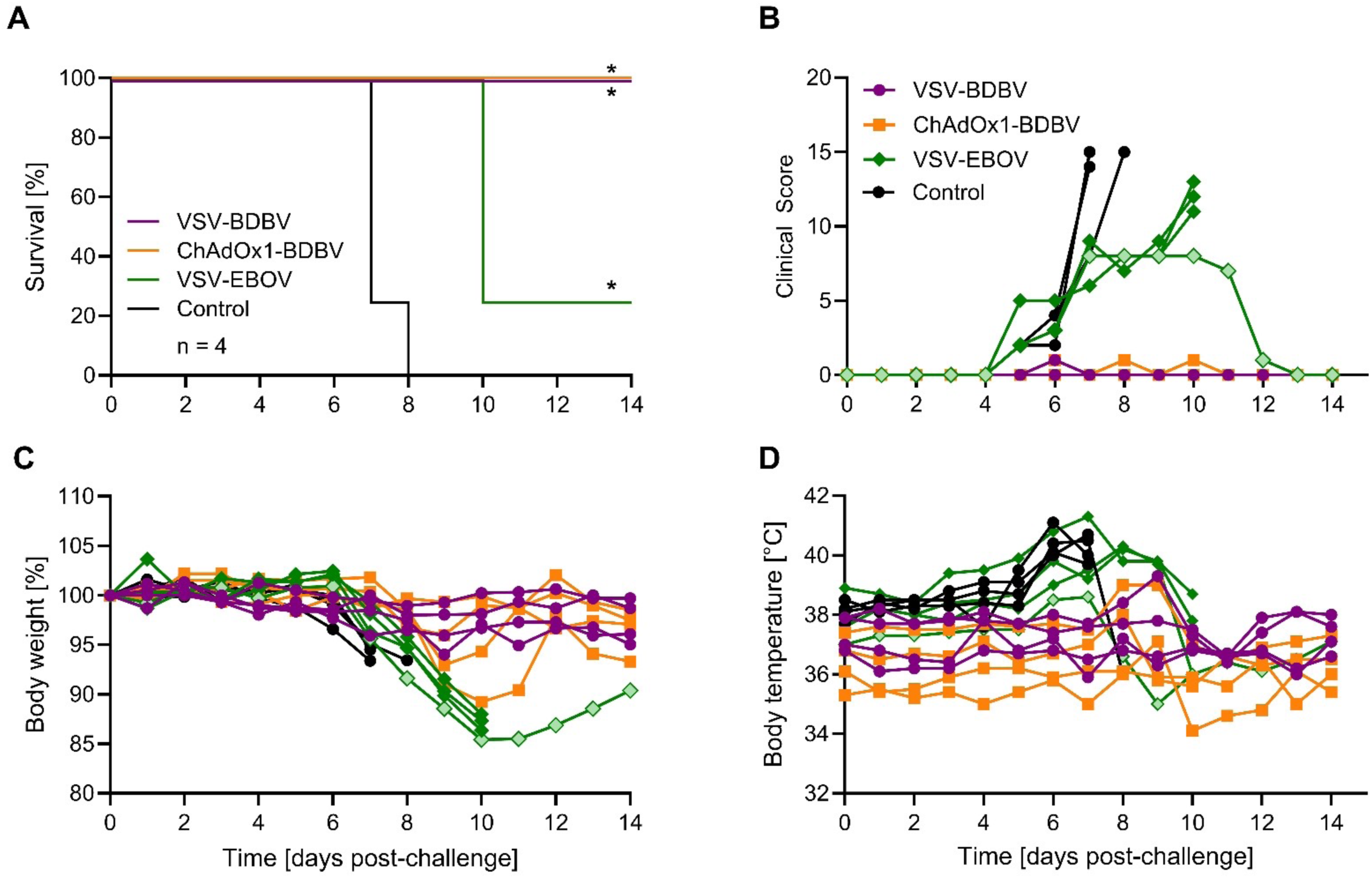
Clinical data of vaccinated ferrets challenged with BDBV. **A** Survival, **B** clinical score, **C** body weight, and **D** body temperature changes of vaccinated ferrets following mucosal BDBV challenge (n=4/group). Data from the VSV-EBOV-vaccinated ferret that survived BDBV infection are depicted in (**B-D**) with light green shading, while the VSV-EBOV non-survivor symbols are dark green. Survival was analyzed using the Log-rank Mantel-Cox test. Statistical significance in comparison to the control group is indicated as *p* < 0.01 (**) and *p* < 0.05 (*).

The VSV-BDBV ferrets had minimal body weight loss **(Figure 2C)** and lack of fever **(Figure 2D)**; the ChAdOx1-BDBV group had elevated temperatures and limited weight loss compared with the control and VSV-EBOV vaccinated ferrets **(Figure 2C‒D)**. While only 25% of the VSV-EBOV vaccinated ferrets survived, their time of euthanasia at 10 DPC was delayed compared to the control group which succumbed 7‒8 DPC. This delay was also reflected in the clinical scores and weight loss trajectory of the VSV-EBOV vaccinated ferrets **(Figure 2C‒D)**. These ferrets developed significant clinical signs of disease including lethargy, diarrhea, and hind-limb paralysis. However, the onset of symptoms in the VSV-EBOV vaccinated ferrets was delayed compared with the control ferrets. Overall, this data demonstrates that both ChAdOx1-BDBV and VSV-BDBV vaccines offer complete protection against lethal mucosal BDBV challenge in ferrets, while VSV-EBOV provided only limited cross-protection.

### VSV-BDBV and ChAdOx1-BDBV inhibit viral replication in ferrets

Quantification of the viral burden in the blood showed that the control ferrets developed high titer viremia before succumbing to disease, while the ChAdOx1-BDBV and the VSV-BDBV vaccinated ferrets had no to minimal viral RNA levels in the blood **(Figure 3A)**. In contrast, BDBV RNA was detected in the blood of the VSV-EBOV vaccinated ferrets starting at 4 DPC and increased at every timepoint until meeting endpoint criteria at 10 DPC. Interestingly, the VSV-EBOV vaccinated ferret that survived the BDBV challenge did not have detectable RNA in the blood until 6 DPC and it never increased to the same magnitude as the 3 other ferrets in this group **(Figure 3A)**. By 14 DPC, all vaccinated ferrets that survived the acute phase of infection had cleared the BDBV RNA from the blood **(Figure 3A)**.

**Figure 3.**
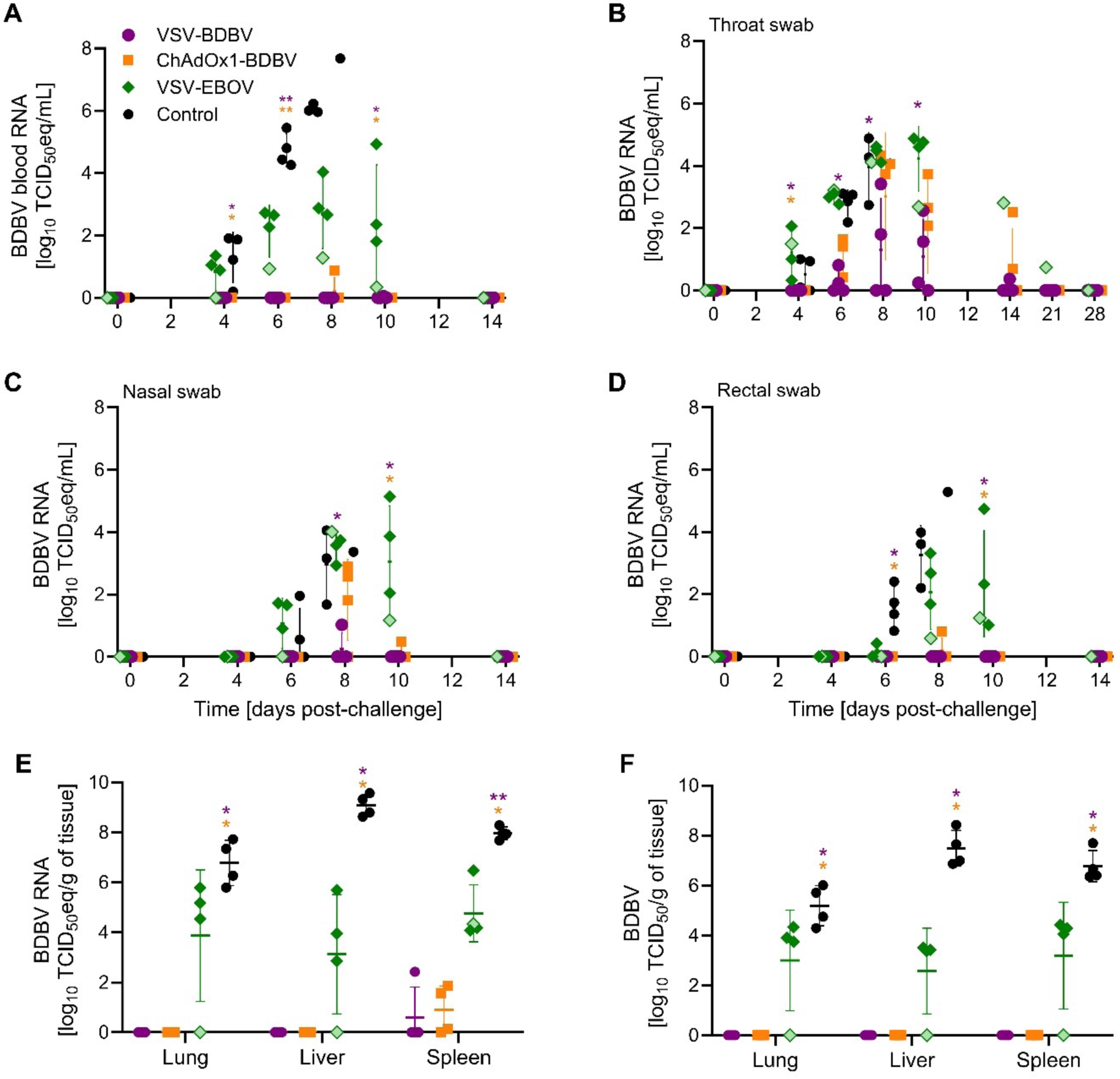
BDBV detection in ferret blood, swabs, and tissues. BDBV RNA levels in the **A** blood, **B** throat, **C** nasal, and **D** rectal swabs of the ferrets challenged with BDBV. **E** BDBV RNA levels and **F** infectious BDBV titers in the liver, lungs, and spleens of the ferrets post-BDBV challenge. Data points for the surviving VSV-EBOV ferret are in light green, while the VSV-EBOV non-survivor symbols are dark green. Datasets show geometric mean and geometric standard deviation and were analyzed using the Kruskal–Wallis test with Dunn’s multiple comparisons. Statistically significant differences are indicated in colors corresponding to the vaccine group as *p* < 0.01 (**) and *p* < 0.05 (*). TCID_50_, median tissue culture infectious dose; eq, equivalent.

Throat, nasal, and rectal swabs were collected at all exams post-challenge to assess both the prevalence and duration of BDBV shedding **(Figure 3B‒D)**. Throat swabs from ChadOx1-BDBV and VSV-BDBV vaccinated ferrets were predominantly negative, with isolated low-level positivity, mainly at 8 and 10 DPC. In control ferrets, throat swabs became positive at 4–6 DPC, and RNA levels increased until euthanasia **(Figure 3B)**. Throat swabs from the VSV-EBOV vaccinated ferrets were positive for BDBV RNA starting at 4 DPC, with levels exceeding those in the BDBV-specific vaccine groups **(Figure 3B)**. RNA levels increased until euthanasia at 10 DPC in the three VSV-EBOV non-survivors but declined at 10 DPC in the VSV-EBOV survivor. Nevertheless, RNA remained detectable in the VSV-EBOV survivor through 21 DPC, indicating prolonged shedding and slower clearance than after BDBV-specific vaccination.

ChAdOx1-BDBV and VSV-BDBV vaccinated ferrets had minimal or no detectable BDBV RNA in nasal and rectal swabs **(Figure 3C‒D)**. In control ferrets, BDBV RNA appeared in both nasal and rectal swabs at 6 DPC and increased thereafter. BDBV RNA in the nasal swabs of the VSV-EBOV-vaccinated ferrets followed a similar trend. At 8 DPC, nasal swab BDBV RNA levels in the surviving VSV-EBOV ferret were comparable to those in the other VSV-EBOV vaccinated and control ferrets. By 10 DPC, however, levels in the survivor were lower than those in the three VSV-EBOV non-survivors **(Figure 3C)**. Nasal and rectal swabs from the VSV-EBOV survivor were negative by 14 DPC, and rectal RNA levels remained lower than those in non-survivors throughout the study **(Figure 3D)**.

### Systemic BDBV spread in non-protected VSV-EBOV vaccinated ferrets

Tissue viral loads were determined in lung, liver, and spleen samples collected at necropsy from all ferrets. The control ferrets that succumbed to infection had high levels of BDBV RNA in all tissues collected at necropsy (7‒8 DPC) **(Figure 3E)**. The three VSV-EBOV vaccinated ferrets that succumbed to acute disease (10 DPC) all displayed viral replication, albeit lower than the controls **(Figure 3E)**. Residual viral RNA was detected in some of the spleen samples of the ChAdOx1-BDBV and VSV-BDBV vaccinated ferrets at study end (28 DPC). The viral RNA levels were absent or significantly decreased compared to the control and VSV-EBOV vaccinated ferrets that succumbed to acute disease **(Figure 3E)**. Interestingly, while we could not detect BDBV RNA in the lung and liver samples of the surviving VSV-EBOV ferret, the viral RNA detected in the spleen of this animal was higher than in any of the other vaccinated survivors (28 DPC). Similar trends were observed when we titered the virus from the tissue samples **(Figure 3F)**. While high levels of BDBV were present in all tissues of the non-protected ferrets with highest levels in the control group, no infectious virus was present in the tissues of the protected, vaccinated ferrets.

ChAdOx1-BDBV- and VSV-BDBV-vaccinated ferrets showed minimal cytokine dysregulation post-challenge, consistent with their mild clinical disease course **(Figure 4)**. In contrast, as disease progressed, control ferrets exhibited marked increases in pro-inflammatory cytokines associated with severe BVD, including IFNγ, IL-12p40, IL-6, IP-10, and TNFα, as well as MCP-1 and MIP-1β. Consistent with BDBV RNA patterns, increases in cytokine levels were greater in VSV-EBOV non-survivors than in the VSV-EBOV survivor **(Figure 4)**.

**Figure 4.**
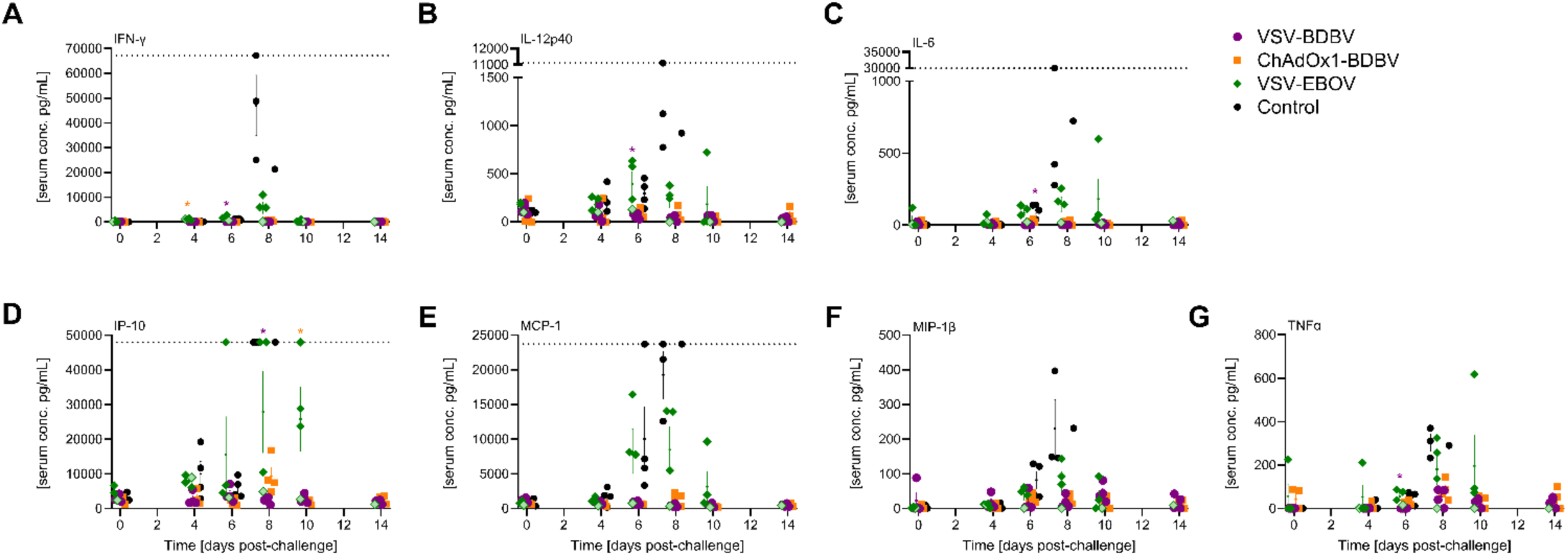
Cytokine responses in vaccinated ferrets after BDBV challenge. Kinetics of **A** IFNγ, **B** IL-12p40, **C** IL-6, **D** IP-10, **E** MCP-1, **F** MIP-1β, and **G** TNFα in ferret serum samples collected after BDBV challenge. Data points for the surviving VSV-EBOV ferret are in light green, while the VSV-EBOV non-survivor symbols are dark green. Mean and standard error of the mean are depicted in all graphs. Dashed line represents the upper limit of detection for the assay. Data sets were analyzed using Kruskal-Wallis test with Dunn’s multiple comparisons; statistically significant differences are indicated as *p* < 0.05 (*).

### BDBV GP-specific IgG and neutralizing titers in vaccinated ferrets pre- and post-BDBV challenge

Humoral immune responses were assessed before and after challenge. At -14 DPC (14 DPV), all ferrets vaccinated with ChAdOx1-BDBV or VSV-BDBV developed similar levels of robust BDBV GP-specific IgG titers **(Figure 5A)**. These antibody levels remained stable through the time of BDBV challenge, indicating that both vaccines elicited early and sustained BDBV GP-specific IgG responses before challenge. As expected, anti-BDBV GP IgG titers increased after challenge in protected ferrets with the BDBV challenge acting as a boost.

**Figure 5.**
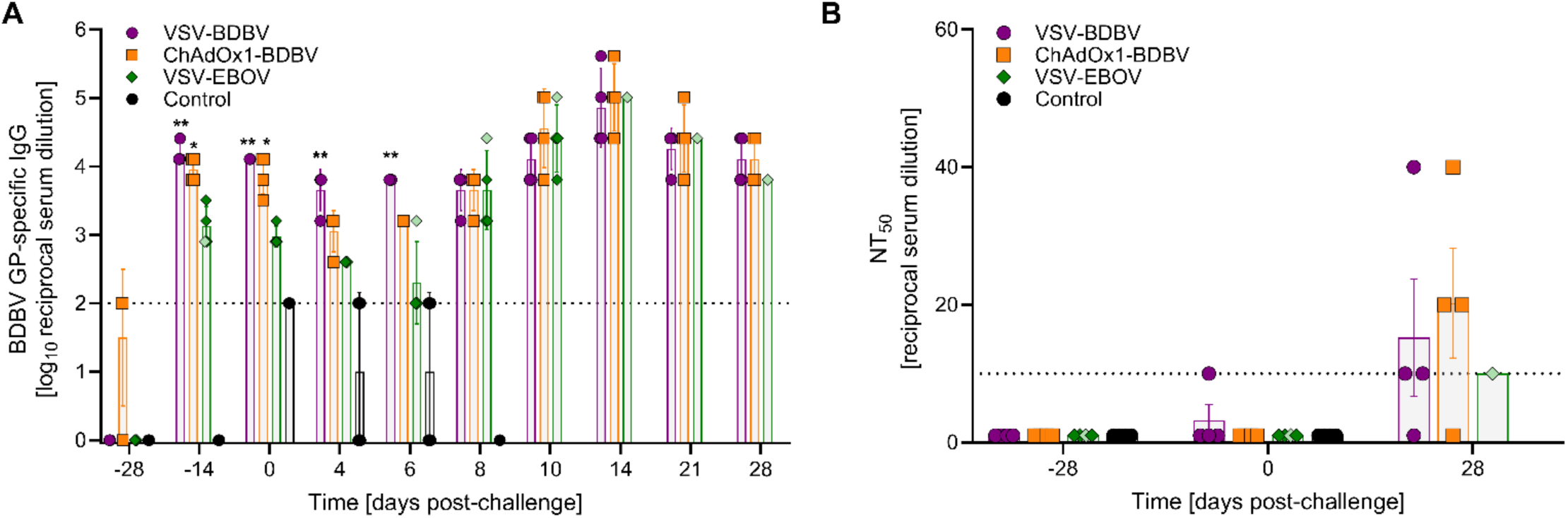
Antigen-specific immune responses in ferrets after vaccination and BDBV challenge. **A** BDBV GP-specific IgG titers in ferret serum were determined following vaccination and BDBV challenge. **B** Serum neutralization presented as 50% neutralization titer (NT_50_) of GFP-positive cells at the time of vaccination, challenge (day 0), and study end (day 28). Data points for the surviving VSV-EBOV ferret are in light green, while the VSV-EBOV non-survivor symbols are dark green. Dotted line represents the limit of detection. The geometric mean and geometric standard deviation are depicted in **A** and the mean and standard error of the mean in **B**. The data was analyzed using the Kruskal–Wallis test with Dunn’s multiple comparisons. Statistical significance in comparison to the control group for **A** is indicated as *p* < 0.01 (**) and *p* < 0.05 (*).

VSV-EBOV vaccination elicited modest levels of cross-reactive IgG against BDBV GP in all 4 ferrets **(Figure 5A)**. Following BDBV challenge, there was a reduction in antibody titers at 4 DPC, but by 6 DPC the surviving VSV-EBOV ferret had a higher antibody titer which subsequently increased to a greater level than the non-survivors in this group. The VSV-EBOV ferrets that succumbed to infection showed an increase in BDBV GP-specific IgG titers between 8 and 10 DPC **(Figure 5A)**. However, the development of this antibody response was delayed compared with the responses observed in the other vaccinated groups and in the surviving VSV-EBOV ferret.

Antibody functionality after challenge was evaluated using a BDBV-GFP neutralization assay **(Figure 5B)**. At 0 DPC, serum neutralizing activity was minimal or undetectable in all vaccinated groups. By 28 DPC, neutralizing activity was detectable in 3/4 ferrets in both the ChAdOx1-BDBV and VSV-BDBV groups, as well as in the surviving VSV-EBOV ferret.

## Discussion

The 2026 outbreak of BVD in the DRC has quickly become the second largest filovirus outbreak ever recorded globally and has impacted numerous provinces with rapid, unprecedented transmission [2, 8]. Despite many efforts to develop vaccines for filoviruses and other emerging viruses, there currently is no licensed vaccine against BDBV. Here, we sought to determine the protective efficacy of two BDBV vaccine candidates, VSV-BDBV and ChAdOx1-BDBV, against mucosal BDBV challenge in ferrets. We also included VSV-EBOV (i.e. the FDA-approved ERVEBO® vaccine), which has been administered to healthcare workers in the DRC and entered the Phase II/III Tumaini trial [18] following preclinical evidence that suggests cross-protection against BDBV infection is possible [15]. A single dose of either ChAdOx1-BDBV or VSV-BDBV uniformly protected ferrets against lethal mucosal BDBV challenge. The BDBV-vaccinated ferrets did not display clinical signs of disease, and viremia was either absent or minimal. In contrast, all VSV-EBOV vaccinated ferrets developed severe disease, with 3/4 succumbing to infection by 10 DPC. This demonstrates that the VSV-EBOV vaccine offers limited protection in ferrets when they are challenged with BDBV by a mucosal route. Overall, this study supports the further clinical development of ChAdOx1-BDBV and VSV-BDBV. Given the limited evidence of the cross-protective potential of VSV-EBOV against BDBV, additional clinical studies are needed to support the use of this vaccine to mitigate the ongoing BDBV outbreak.

Glycoproteins vary considerably among orthoebolaviruses, with amino acid sequence differences reaching up to 59% among some species [25]. This significant variation makes it difficult to determine whether the licensed EBOV vaccine provides complete protection against BDBV infection in humans. A previous study in NHPs assessed the efficacy of VSV-EBOV against BDBV in 2 formulations: as a mixture with VSV-SUDV and as prime-boost regimen with VSV-SUDV as the prime vaccination and VSV-EBOV administered as the boost [15]. Interestingly, the prime-boost resulted in 100% survival following BDBV infection, whereas the single-injection mixed vaccine did not provide any survival benefit. Because BDBV infection is not uniformly lethal in NHPs and the study group sizes were small, additional studies are needed to confirm the cross-protective efficacy of this heterologous vaccine regimen. More recently, single-dose VSV-EBOV vaccination was assessed for cross-protection against BDBV in the uniformly lethal ferret model using IM BDBV challenge. VSV-EBOV vaccination resulted in 100% survival against BDBV with minimal clinical signs displayed by the vaccinated animals [26]. Notably, this previous study used IM BDBV challenge, which is not a natural route of infection. In contrast, we used IN BDBV challenge, providing a distinct model for evaluating vaccine-mediated protection following mucosal exposure. Given that BDBV exposure in humans is most likely to occur through contact with bodily fluids to mucosal surfaces [24], it is critical that additional studies exploring the cross-protective efficacy of VSV-EBOV against BDBV challenge are performed using mucosal exposure routes.

This is the first study outlining the preclinical development of the ChAdOx1-BDBV vaccine and investigating whether a single dose of ChAdOx1-BDBV can protect against lethal BDBV infection. The ChAdOx1 platform is well-suited to outbreak responses: these vaccines can be rapidly updated against new pathogens and have shown robust immunogenicity and protection in challenge studies after a single immunization against a range of outbreak pathogens [27, 28], importantly ChAdOx1 has also demonstrated rapid and robust immunogenicity in a range of age groups, including children, and immunocompromised individuals [29–36]. Furthermore, ChAdOx1 vaccines have an established pipeline for low-cost manufacturing at a global scale and are readily useable and deployable because of their cold-chain requirements [37–39]. These features enabled the rapid production of over 600,000 doses of the ChAdOx1-BDBV candidate by 21^st^ of June and facilitated entry into clinical trials within 57 days of the PHEIC announcement by the WHO. These findings further support the continued clinical development of the ChAdOx1-BDBV vaccine.

Compared with controls and VSV-EBOV-vaccinated ferrets, VSV-BDBV- and ChAdOx1-BDBV-vaccinated ferrets had substantially less viral RNA in nasal, throat, and rectal swabs. Low-level, intermittent RNA was detected in throat swabs from both BDBV-specific vaccine groups, indicating improved control of viral replication and shedding. In contrast, VSV-EBOV-vaccinated ferrets had more extensive and prolonged RNA detection across all swab sites, persisting in the surviving animal’s throat through 21 DPC. Reduced shedding after BDBV-specific vaccination may limit transmission, whereas prolonged shedding after heterologous vaccination may hinder outbreak control. However, because RT-qPCR does not confirm infectious virus, further studies are needed to determine whether RNA levels correspond to transmission risk.

Because of the limited availability of ferret-specific reagents, we were unable to assess vaccine-induced cellular immune responses in this study. Future preclinical studies should therefore investigate differences in cellular responses elicited by the BDBV vaccine platforms. Prior work has shown that the ChAdOx1 platform can induce robust and early antigen-specific humoral and cellular immune responses [40, 41]. Accordingly, measuring the T cell responses generated by ChAdOx1-BDBV would be particularly valuable, as this component of immunity has been shown in other studies [42–44] to significantly contribute to protection against filovirus challenge and may contribute to the effectiveness of ChAdOx1-BDBV.

Additional assays are also needed to characterize the functionality of the humoral responses elicited by the different vaccine groups, particularly the BDBV-specific vaccine groups compared with the VSV-EBOV group. At 14 DPV, robust anti-BDBV GP IgG titers were detected in the ferrets vaccinated with VSV-BDBV or ChAdOx1-BDBV, which correlated with the 100% survival rate and lack of disease observed in both these groups. Although VSV-EBOV vaccination induced cross-reactive antibodies against BDBV GP, it did not fully protect the ferrets from infection. The decrease in cross-reactive antibody titers in these ferrets following challenge is indicative of antibody consumption by systemic BDBV replication. The surviving ferret had the fastest anamnestic response, while a delay in this response may explain why the others succumbed to infection. Our finding that VSV-EBOV can elicit cross-reactive antibodies against BDBV GP aligns with a recent study [45] showing that banked serum samples from VSV-EBOV vaccinated ferrets also had cross-reactive anti-BDBV GP IgG antibodies. However, our study suggests that these antibodies may not confer protection against mucosal BDBV challenge. Evaluating differences in antibody functionality may reveal why these cross-reactive antibodies were insufficient to fully inhibit mucosal BDBV infection. Overall, broader characterization of the type of immune responses elicited by each platform is needed to improve our understanding of correlates of protection against BDBV.

In conclusion, ferrets vaccinated with VSV-EBOV where not fully protected against BDBV infection, shed the virus longer and had higher blood and tissue viral loads compared to the other vaccinated groups, suggesting that this vaccine provided only a limited benefit against BDBV infection and would likely not stop viral transmission. While in contrast, a single immunization with either ChAdOx1-BDBV or VSV-BDBV prevented the development of lethal disease following mucosal BDBV exposure. Both vaccines limited viral shedding and the presence of virus in the blood and tissues, supporting their ability to protect against severe disease and reduce viral transmission. The ChAdOx1-BDBV vaccine has entered a Phase I clinical trial in the UK, with all participants receiving their first dose, and a Phase Ib trial in Uganda. This vaccine has now been recommended for entry into the Phase II/III Tumaini trial in the DRC, and over 600,000 doses have been manufactured by the Serum Institute of India.

The VSV-BDBV vaccine is in clinical production and testing by the International AIDS Vaccine Initiative [46] and Public Health vaccines [47].These findings support the continued development and use of VSV-BDBV and ChAdOx1-BDBV against BDBV in the ongoing and future outbreaks.

## Methods

### Ethics Statement

All mouse studies were carried out in accordance with the UK Animals (Scientific Procedures) Act (ASPA) 1986 at the University of Oxford following ethical review by the University of Oxford Animal Welfare and Ethical Review Board (AWERB). All mouse procedures were performed under project license number PP2421539 granted by the UK Home Office. All work with BDBV was performed using standard operating procedures (SOPs) approved by the Rocky Mountain Laboratories (RML) Institutional Biosafety Committee (IBC) in the maximum containment laboratory at the RML, Division of Intramural Research, National Institute of Allergy and Infectious Diseases, National Institutes of Health. Ferret work at RML was done in strict accordance with the recommendations provided in the Guide for the Care and Use of Laboratory Animals of the National Institutes of Health (NIH), the Office of Animal Welfare, and the United States Department of Agriculture. Additionally, ferret work at RML was approved by the RML Animal Care and Use Committee (ACUC). The RML ACUC specified and approved the clinical score parameters for endpoint criteria that were used to determine when animals were humanely euthanized. The ferrets were housed under controlled conditions of light, temperature, and humidity (12-h light: 12-h dark cycles). Food and water were provided *ad libitum*. All procedures were carried out by trained personnel.

### Cells and Viruses

Vero E6 cells (*Mycoplasma* negative) were cultured at 37°C and 5% CO_2_ in Dulbecco’s modified Eagle’s medium (DMEM) (Thermo Fisher Scientific, Waltham, MA) containing 10% fetal bovine serum (FBS) (Wisent Inc., St. Bruno, Canada), 2 mM L-glutamine, 50 U/mL penicillin, and 50 mg/mL streptomycin (all supplements from Thermo Fisher Scientific). VSV-EBOV and VSV-BDBV were constructed in-house as previously described [48] and propagated and titered on Vero E6 cells. BDBV strain 200706291 (GenBank accession No. MK028856.1) was propagated and titrated on Vero E6 cells and stored in liquid nitrogen until the challenge of the ferrets. The viral sequences were confirmed via next-generation sequencing on the MiniSeq platform (Illumina, San Diego, CA, USA).

ChAdOx1-BDBV was constructed as previously described using the 2007 Uganda BDBV GP strain (YP_003815435.1) (see supplementary methods) [49]. Briefly, Adenoviral genomes were linearised by PmeI digest prior to transfection and propagation in HEK293-Trex cells. Recombinant adenoviruses were purified from infected cell lysates by sequential isopycnic and discontinuous caesium chloride ultracentrifugation. For the ChAdOx1-BDBV vaccine used in the ferret challenge experiment, vectors were derived from the same single viral clone that entered clinical production. ChAdOx1 BDBV infectious units (IU) were titrated by hexon immunostaining and viral particle (VP) counts were measured by ultraviolet spectrophotometry. All vectors were sterility tested prior to *in vivo* work.

### Mouse Study Design

6-week or older BALB/c, CD1 or C57/BL6 mice were housed in groups of 5-6 under specific pathogen free conditions in individually ventilated cages with a 12:12 light-dark cycle and ad libitum food and water. Female BALB/c mice were immunized with 1×10^8^ infectious units (IU) of ChAdOx1-BDBV or a ChAdOx1-GFP control prior to culling on day 14 (n=6) or on day 28 (n=6, n=3 controls) post-vaccination. Female C57/BL6 mice were immunized with 1×10^10^ viral particles (VP) of ChAdOx1-BDBV or a ChAdOx1-GFP control prior to blood sampling by superficial tail bleed on day 7 (n=4, n=2 control) and day 11 (n=8, n=3 control) and euthanized on day 14 (n=8, n=3 control). Female CD1 mice were immunized with 1×10^8^ infectious units (IU) of ChAdOx1-BDBV (n=10) or a ChAdOx1-GFP control (n=10) prior to blood sampling by superficial tail bleed on day 7 and day 11 and euthanized on day 14. All mice were euthanized using a Schedule 1 approved method by terminal cardiac bleed under anesthesia followed by cervical dislocation. Blood samples were allowed to clot prior to centrifugation and collection of serum samples, which were stored at -20°C. Spleens were collected for assessment of cellular responses. Spleens were processed to a single cell suspension and filtered through a 70 μM cell strainer prior to lysis of erythrocytes using ammonium chloride potassium buffer. Splenocytes were resuspended in complete DMEM prior to counting using a Countess cell counter.

### IFNγ Enzyme Linked ImmunoSpot (IFNγ-ELISpot) assay

For measurement of interferon γ (IFNγ)-producing splenocytes in mice, multiscreen 96-well hydrophobic PVDF plates (Millipore, Burlington, MA) were coated with a rat anti-mouse IFNγ mAb (Clone: AN18) (Mabtech, Cincinnati, OH) prior to blocking with DMEM and plating of murine splenocytes. Splenocytes were re-stimulated with 2 μg/mL pools of 15mer peptides spanning the BDBV GP with 11 amino acid (aa) overlap (Mimotopes, Australia) for 16-18 hours at 37°C, 5% CO_2_. Plates were washed with PBS before incubation with 1 μg/mL biotinylated rat anti-mouse IFNγ mAb (clone: R4-6A2, Mabtech) for 2 hours. After washing, plates were incubated for 1 hour with 1 μg/mL Streptavidin-Alkaline phosphatase (Mabtech). Plates were washed with PBS before addition of AP-conjugate substrate buffer (BioRad). After spot development, plates were washed and left to dry before counting the number of spots per well using an AID ELISpot Reader. Cell counts were multiplied by cell dilution factor before subtraction of the background count from unstimulated splenocytes to give the total IFNγ spot-forming cells (SFC) per 10^6^ splenocytes.

### Intracellular cytokine staining (ICS)

For measurement of intracellular cytokines, splenocytes were incubated with a pool of peptides spanning the BDBV GP at 2 μg/mL concentration. As negative controls, splenocytes were incubated will media only; as positive controls, splenocytes were incubated with a 1:1000 dilution of eBioscience Cell Stimulation Cocktail (Invitrogen, Carlsbad, CA). Splenocytes were incubated for 2 hours in a 37°C, 5% CO_2_ incubator before addition of BD Golgiplug^TM^. Cells were incubated for a further 4 hours prior to overnight incubation at 4°C. Cells were pelleted then washed with PBS prior to staining with Zombie NIR Live/Dead dye for 20 minutes at 4°C in the dark. Cells were then stained with surface markers for prior to fixation in BD Cytofix/Cytoperm^TM^ solution and permeabilization with PERM/Wash^TM^ for staining of intracellular cytokines. For staining of surface markers, cells were incubated with Fc block (Cat No: 14-0161-86, Thermo Fisher Scientific) and multiple extracellular markers **(Supplemental Table 1).** For staining of intracellular cytokines, cells were incubated with the Fc block and stained with various intracellular markers **(Supplemental Table 1).** Data were acquired on a Cytek Aurora Evo (Cytek Biosciences) with analysis on OMIQ; the gating strategy is provided in supplemental figure 2.

### Ferret Study Design

A total of 16 domestic ferrets (*Mustela putorius furo*), 8 males and 8 females, 18-19 weeks old and between 0.6 - 1.4 kg in weight were used for this study. Ferrets (n=4/group) were IM vaccinated with either 1×10^9^ infectious units (IU) ChAdOx1-BDBV, 1×10^6^ particle forming units (PFU) VSV-BDBV, or 1×10^6^ PFU VSV-EBOV. All vaccines were administered IM on day -28 relative to BDBV challenge. Naïve ferrets (n=4) served as the control group. Blood was collected on 14 DPV to measure BDBV GP-specific antibody titers. On 0 DPC, all ferrets received an IN dose of 1,000 TCID_50_ of BDBV. Examinations on anesthetized animals included the collection of rectal temperature, swabs and blood and were performed on 0, 4, 6, 8, 10, 14, 21, and 28 DPC. The ferrets were observed daily for clinical signs of disease and euthanized when IACUC-approved endpoint criteria were met. The study ended at 28 DPC when all surviving animals were humanely euthanized. Following euthanasia, a necropsy was performed, and various tissue samples were collected for analysis.

### Viral RNA Extraction and Quantification

RNA was extracted from ferret EDTA blood and swab samples (throat, nasal, rectal) using the QIAamp Viral RNA Mini Kit (Qiagen, Hilden, Germany) per the manufacturer’s protocol. Each swab sample was submerged in 1 mL of plain DMEM and vortexed before RNA extraction. For each tissue sample, a maximum of 30 mg was processed, and RNA was extracted with the RNeasy Mini Kit (Qiagen) following the manufacturer specifications. One-step RT-qPCR for genomic viral RNA specific to the BDBV L gene was performed using a previously described primer and probe set [16]. RNA from the BDBV stock was extracted the same way and used alongside samples as standards with known concentrations [22].

### BDBV Titers

BDBV titers in EDTA whole blood and tissue homogenates were determined using high-passage (>90 passages) Vero E6 cells as previously described [22]. The 50% tissue culture infectious dose (TCID_50_) was calculated for each sample at 14 days later using the Reed and Muench method [50].

### Antigen-Specific ELISA

For measurement of serum total IgG in mice, enzyme-linked immunosorbent assays (ELISAs) were performed using Nunc Maxisorp 96-well flat-bottom plates (Thermo Fisher Scientific). The plates were coated with 1 μg/mL of pre-fusion stabilized BDBV GPΔTM (see supplementary methods) diluted in PBS and stored overnight at 4°C for at least 16 hours. Plates were washed with PBS with 0.05% Tween20 (PBST) prior to blocking with 1% Blocker^TM^ Casein in PBS (Thermo Fisher Scientific). A standard pool of high titer murine sera, obtained by immunization of CD1 mice with three doses of BDBV GPΔTM (IBT Bioservices, Rockville, MD, USA) adjuvanted with AddaVax, was added in duplicate in serial dilutions (1:600 to 1:614,400) to each plate. Samples were diluted in Blocker Casein in PBS and added at a single dilution in duplicate. Plates were washed with PBST prior to addition of alkaline-phosphatase (AP) conjugated goat anti-mouse IgG (Fc-specific) (Sigma) at a 1:5,000 dilution in Blocker Casein in PBS. Plates were washed with PBST prior to development using pNPP (Sigma-Aldrich) diluted in Pierce^TM^ Diethanolamine Substrate Buffer (Thermo Fisher Scientific). Absorbance values (OD405nm) were measured using the ELx800 Microplate reader (BioTek, Santa Clara, CA) reader. The standard pool was assigned arbitrary ELISA units (EU), and a 4-parameter logistic curve was plotted for the standard curve for each plate. The EU per sample were then interpolated from the measured OD405nm values and corrected for dilution factor to obtain the total IgG titer in EU for each sample. For measurement of IgM in mouse serum samples, the same protocol for mouse total IgG ELISAs was used with the following exceptions. Plates were coated at 2 μg/mL and an AP-conjugated goat anti-mouse IgM secondary antibody (1:5,000 dilution) was used for staining. All samples were added at a 1:100 dilution, with the same positive control sample added to each plate. A single OD405nm absorbance reading was recorded for each sample when the positive control sample reached 3.0 OD405nm.

ELISAs for serum total IgG in ferrets were performed as previously described [28]. Briefly, ELISA plates were coated overnight with 0.5 µg/mL of recombinant BDBV GPΔTM (IBT Bioservices, Rockville, MD, USA). The plates were then washed 3 times with PBS+0.05% Tween and blocked with 5% milk buffer. The serum samples were initially diluted at 1:100 and then 4-fold serial dilutions afterwards. A ferret-specific secondary antibody was used to measure IgG levels (Invitrogen). Optical density was measured at 405 nm using a GloMax Plate Reader (Promega, Madison, WI). Baseline samples from naïve ferrets were used to determine the cutoff value (mean OD plus three times the standard deviation). Post-challenge ferret sera were inactivated using γ-irradiation [51, 52] and removed from the maximum containment laboratory according to the RML IBC-approved SOPs.

### Neutralization

Neutralization assays were performed as previously described [22]. Vero E6 cells were seeded in 96-well plates 24 hours before the assay was performed. Serum samples were heat-inactivated at 56 °C for 30 min and serially diluted 7-fold in DMEM. Equal amounts of BDBV-GFP were mixed with the serum dilutions at a MOI of 0.1. The mixtures were then incubated for 1 hour at 37 °C. The serum-virus mixtures were then transferred to the cells and incubated at 37 °C for 24 hours. The cells were then fixed using 4% paraformaldehyde and resuspended in FACS buffer (1x PBS, 1% FBS, 5 mM EDTA). Data from the samples was acquired using a Cytoflex-S (Beckman Coulter, Brea, CA) and was analyzed using FlowJo v10 (Waters Biosciences, Ashland, OR). The data was analyzed using the GFP-positive cell count to calculate neutralizing titer at 50% (NT_50_). Naïve ferret serum samples were used to calculate the NT_50_ threshold cutoff.

### Serum Cytokine Quantification

The ferret Cytokine Panel 2 13-plex (Ampersand Biosciences, Lake Clear, NY) was used to screen cytokine and chemokine levels in ferret serum according to manufacturer’s instructions. The assay was analyzed using a Luminex xMAP INTELLIFLEX (Luminex Corporation, Austin, TX). The cytokine/chemokine results were determined by extrapolating the analyte concentration from the measured mean fluorescence intensity value using the standard curve. Values below the limit of detection of the assay were given the value of 1.

## Statistical Analyses

All statistical tests were performed in Graphpad Prism Version 11.0.1.

## Data Availability

Data supporting the findings of this study are available at figshare upon publication.

## Acknowledgments

We thank the Viral Vector Core Facility (VVCF) and Clinical Biomanufacturing Facility (CBF) at the University of Oxford for the production of the ChAdOx1-BDBV vaccines used in this study. We would also like the acknowledge the staff at the University of Oxford Biomedical Services FGF facility for their support of the mouse studies outlined in this work. Funding was provided in part by CEPI to TL.

We thank the staff of the Rocky Mountain Veterinary Branch (NIAID) for their support and care of the ferrets during this study. Additionally, we would like to acknowledge the staff supporting the maximum containment laboratory operations at RML. This research was supported for the most part by the Intramural Research Program of the National Institutes of Health (NIH; ZIA AI001254 to AM). The contributions of the NIH authors are considered Works of the United States Government. The findings and conclusions presented in this paper are those of the authors and do not necessarily reflect the views of the NIH or the U.S. Department of Health and Human Services.

## Author Contributions

Conceptualization: TL (mice), AM (ferrets)

Methodology: all authors

Investigation: EW, ATS, JFR, RAM, FBG, SvT, JAH, KC, PT, MG, FNLM, PP, NB, AM, CL, KH

Funding Acquisition: TL, AM

Project Administration: TL, AM

Supervision: TL, AM

Writing – original draft: EW, AS, AM

Writing – review and editing: all authors

## Materials & Correspondence

All material requests and correspondence should be addressed to Teresa Lambe and Andrea Marzi.

## Supplementary Methods

### ChAdOx1-BDBV Design & Construction

ChAdOx1 is an E1/E3 deleted replication incompetent adenoviral vector derived from Chimpanzee Adenovirus Y25, with the native E4 ORF4, 6 and 6/7 regions replaced with the corresponding regions from human adenovirus 5 [1] . The codon optimised BDBV GP (NCBI: YP_003815435.1) gene was synthesised by Twist Biosciences and the tPA leader sequence was synthesised as an oligonucleotide by Merck. The tPA sequence and BDBV GP were cloned into an expression cassette by NEBuilder HiFi assembly downstream of a human cytomegalovirus (CMV) immediate early promoter (with intron A and tetO repression elements) and upstream of a bovine growth hormone polyadenylation signal. The expression cassette was transferred into the E1 locus of the ChAdOx1 genome in a bacterial artificial chromosome (BAC) by Gateway Recombination (Invitrogen). BAC genomes were cultured in DH5a E. coli and purified by midiprep (Qiagen)

### Production of pre-fusion stabilized BDBV GPΔTM

All enzymes were purchased from New England Biolabs. Synthetic BDBV DNA was obtained from Twist Biosciences. PCR-based mutagenesis was used to introduce the prefusion, trimer-stabilizing T577P and K588F mutations [2]. The DNA encoding the ectodomain (residue 1 to 655) was then PCR-amplified and ligated into a modified pOPIN-vector for expression in insect cells [3, 4]), downstream of a p10 promotor and upstream of the sequence encoding an enterokinase site followed by a Twin-Strep tag [5]. The sequence of the constructs was confirmed by Sanger sequencing (Eurofins). To generate recombinant baculovirus, *Spodoptera frugiperda* (*Sf*9) cells were co-transfected with the pOPIN-BDBV plasmid and *flash*BAC Gold baculovirus vector (Oxford Expression Technologies) using Cellfectin II (Invitrogen). The BDBV construct was expressed in suspension cultures of baculovirus-infected *Sf*9 cells in SF900II medium (Gibco; 27.5 °C, 120 rpm).

Four days post-infection, the insect-cell culture medium was supplemented with Tris pH 8.0 (to 10 mM) and EDTA (to 1 mM), clarified (4500 x g, 120 min), filtered over 500 ml 0.2 um PES stericup filters (Millipore) and passed over a column containing 0.5-ml (per liter medium) Strep-Tactin XT 4Flow high capacity resin (IBA Lifesciences) by gravity flow at 4 °C. The resin was washed with 100 mM Tris pH 8.0, 150 mM NaCl, 0.5 mM EDTA (2 x 25 ml) and the BDBV protein eluted with this buffer supplemented with biotin (to 50 mM; Sigma Aldrich). The eluate was concentrated using a 30 kDa molecular weight cut-off (MWCO) centrifugal filter device (Amicon, Millipore) and submitted to size-exclusion chromatography over a Superdex 200 increase 10/300 GL column (Cytiva), using a 10 mM Tris (pH 8.0) running buffer containing 150 mM NaCl. The trimer-containing fraction was concentrated (as above), flash-frozen and stored at -80°C.

---

**Supplemental Figure 1.**
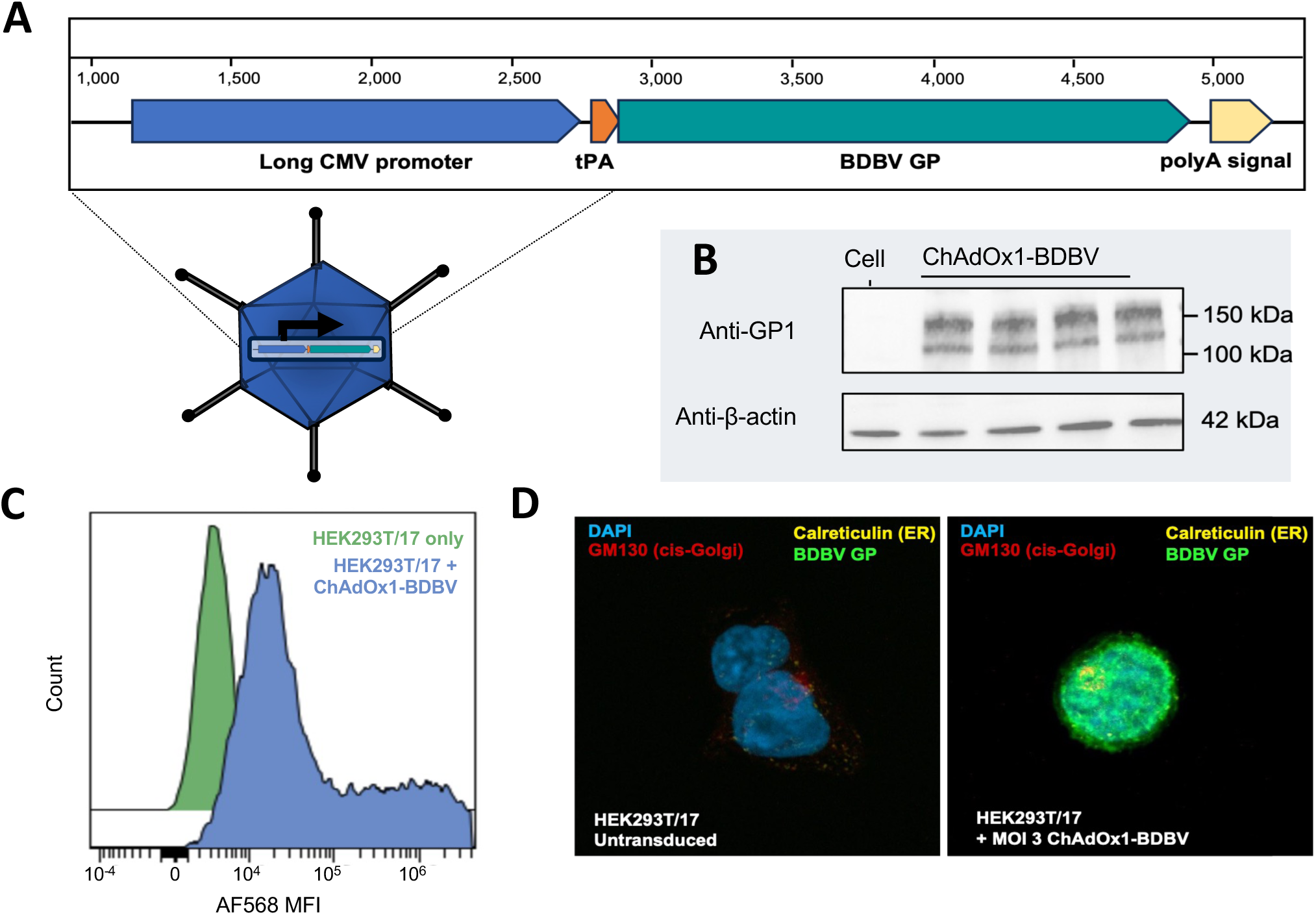
ChAdOx1-BDBV construct design and BDBV GP expression. **A** Schematic illustrating E1 expression cassette encoded by ChAdOx1-BDBV. Long CMV promoter = immediate early human cytomegalovirus (CMV) promoter with intron A element and tet operon repression elements; tPA = tissue plasminogen activator signal peptide; BDBV GP = codon-optimised Bundibugyo virus (BDBV) glycoprotein (GP) gene; polyA signal = bovine growth hormone polyadenylation signal. Scale bar shows size of expression cassette in base pairs (bp). **B** Western blot of cell lysates from uninfected (Lane 1) or ChAdOx1-BDBV infected (Lanes 2-5) HEK293T/17 cells probed with anti-BDBV GP1 (top) or anti-β-actin antibodies (bottom) after reducing SDS-PAGE. Cell lysates were collected 24 hours post-infection at a multiplicity of infection (MOI) of 3. Molecular weights from protein standards are indicated in kiloDaltons (kDa). **C** Measurement of cell-surface BDBV GP by flow cytometry in uninfected (green) or cells ChAdOx1-BDBV infected HEK293T/17 cells (blue). Cells were stained 48 hours after infection using rabbit polyclonal anti-BDBV GP sera and an AF568-conjugated anti-rabbit IgG secondary. **D** Immunofluorescence staining of untransduced (left) or ChAdOx1-BDBV infected (right) HEK293T/17 cells stained using DAPI, anti-Calreticulin, anti-GM130 and mouse polyclonal anti-BDBV GP sera with an AF488-conjugated anti-mouse secondary antibody. Cells were stained 48 hours after infection at 3 MOI.

**Supplemental Figure 2.**
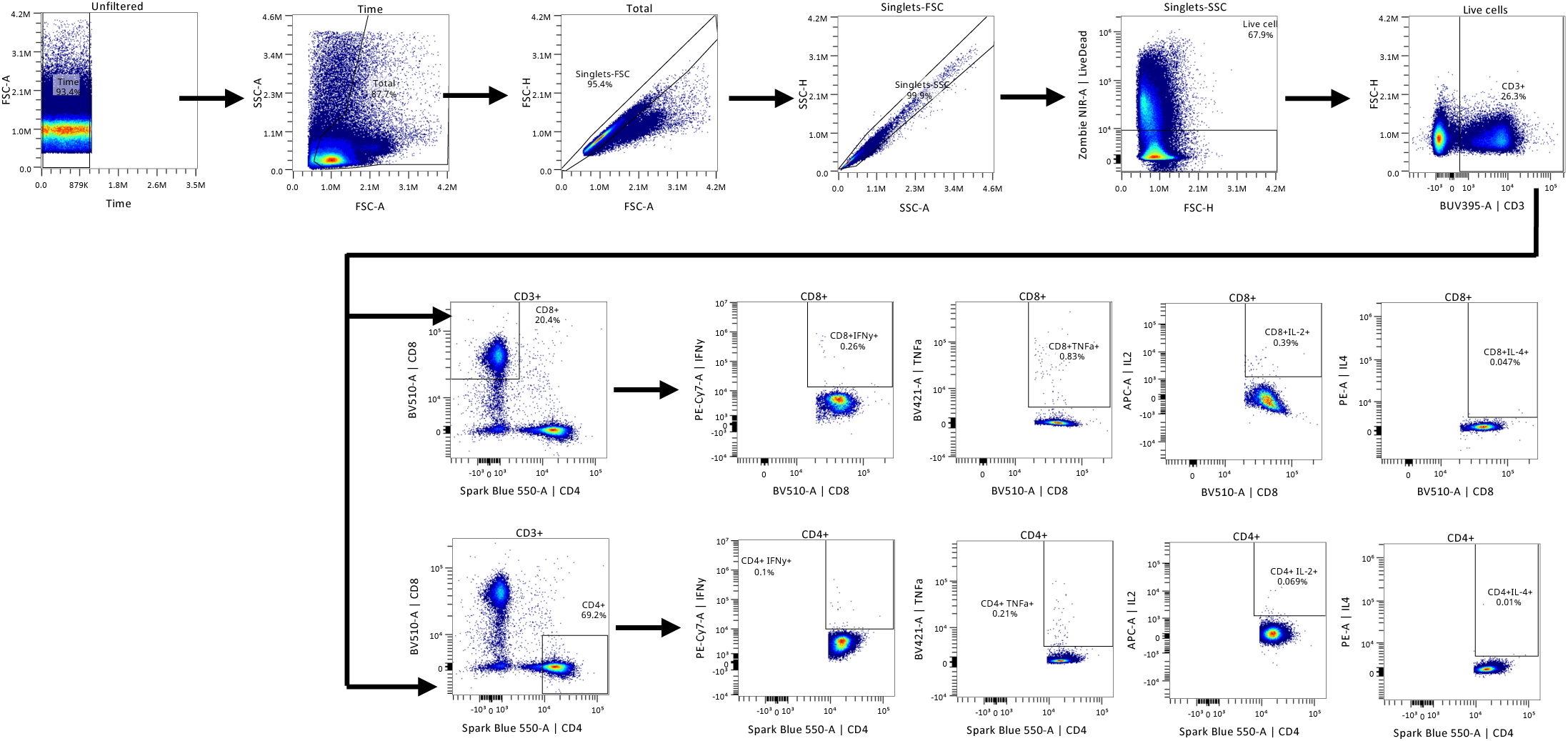
Gating strategy for murine intracellular cytokine staining. Exemplar gating strategy for flow cytometry with intracellular cytokine staining from a single sample after BDBV GP peptide stimulation.

**Supplemental Table 1.** Antibodies used to stain mouse splenocytes following peptide stimulation for flow cytometric analysis.

| **Extracellular Staining** |  |  |  |
| **Target** | **Fluorophore** | **Catalog No.** | **Manufacturer** |
|---|---|---|---|
| **CD3** | BUV395 | 569614 | BD Biosciences |
| **CD4** | SparkBlue 550 | 100474 | BioLegend |
| **CD8** | BV510 | 100752 | BioLegend |
| **CD69** | BV650 | 104541 | BioLegend |
| **CD62L** | PerCP | 104430 | BioLegend |
| **CD44** | AF488 | 103016 | BioLegend |
| **CD127** | BUV737 | 612841 | BD Biosciences |
| **Intracellular Staining** |  |  |  |
| **TNFα** | BV421 | 506328 | BioLegend |
| **IL-2** | APC | 503810 | BioLegend |
| **IFNγ** | PE-Cy7 | 163508 | BioLegend |
| **IL-4** | PE | 504104 | BioLegend |

